# Spatial and temporal increase of Hunter-Gatherer–Farmer admixture along the Continental Neolithic route

**DOI:** 10.64898/2026.12.17.774780

**Authors:** Alexandros Tsoupas, Mathias Currat

**Affiliations:** Department of Genetics and Evolution, AGP Laboratory, University of Geneva, Geneva 1205, Switzerland; Institute of Genetics and Genomics in Geneva (IGE3), University of Geneva, Geneva 1211, Switzerland

**Author notes:** Corresponding author: Mathias Currat; Quai Ernest-Ansermet 30, 1205 Geneva, Switzerland.

**Keywords:** Population Genomics, Admixture, Ancient humans, Simulations

## Abstract

During the Neolithic transition in Europe, farming was introduced by populations migrating from Anatolia and gradually replaced hunting and gathering as the predominant subsistence strategy. However, the nature of interactions between farmers and hunter-gatherers during this transition remains poorly understood. A recent study inferred that admixture rates between farmers and hunter-gatherers increased locally over time, contributing to the genetic makeup of later European populations, but provided inconclusive evidence for spatial variation in admixture rates along the Continental route extending from Anatolia to Central Europe. Here, we analyzed a large paleogenomic dataset of 335 Neolithic individuals distributed along this route, using spatially explicit simulations and Bayesian inference to investigate whether admixture rates between hunter-gatherers and farmers varied across regions. Our results corroborate the finding that admixture rates increased with the duration of local coexistence between the two populations and further infer a spatial increase in admixture rates as farmers expanded farther from Anatolia into Europe. Together, these temporal and spatial changes in admixture rates provide a demographic explanation for the variation in hunter-gatherer ancestry observed along the Continental route. Our study highlights the value of spatially explicit paleogenomic simulations for inferring key parameters of past population dynamics.

**Significance statement:** The transition from hunting and gathering to farming in Neolithic Europe was driven largely by migration from Anatolia. As farmers expanded across Europe, they admixed with local hunter-gatherers, resulting in varying levels of hunter-gatherer genomic ancestry among European populations. Here, we combine Neolithic paleogenomic data with computational simulations to investigate the demographic processes underlying this geographic variation in ancestry. We infer that the rate of admixture between farmers and hunter-gatherers increased not only with the duration of local coexistence between the two populations, but also with geographic distance from the expansion’s origin. Our results provide a demographic explanation for the geographic variation in hunter-gatherer ancestry along the Continental route of the Neolithic expansion into Europe.

## Introduction

The Neolithic transition is a pivotal event in European Prehistory, leading to the replacement of the hunter-gatherer way of life by farming (1). This shift in culture and economy, which started ∼8,500 years before present (YBP), was triggered by the migration of early Neolithic farmers (NFs) from western Anatolia and the Aegean into Europe (2–4). Migrating NFs came into contact with European pre-Neolithic hunter-gatherers (HGs), who descended from the early settlement of the continent during the out-of-Africa expansion of modern humans ∼45,000 YBP (5, 6). During the more than three millennia during which agriculture spread along the Danubian corridor from the Balkans to Central Europe, known as the “Continental route”, NFs and HGs coexisted and came into contact to varying degrees (7) However, both the intensity and the nature of these contacts remain debated. Some studies suggest little or no contact between the two populations (8, 9), whereas others argue for frequent contacts and exchanges (10, 11). Their relationships may also have ranged from hostile (12) to cooperative (13). However, both NFs and HGs have been shown to have contributed to the genetic makeup of modern European populations (7, 14). Understanding how frequently and under what circumstances NFs and HGs interacted has therefore remained a long-standing question in archaeology, anthropology, and genetics (e.g. 15).

The sequencing of ancient genomes, together with the development of methods for estimating population admixture from genomic data (i.e. 16, 17) has opened new avenues for investigating the relationship between HGs and NFs. One major finding is that the early NF populations in Europe generally carried very low levels of HG ancestry (the proportion of their genomes inherited from pre-Neolithic hunter-gatherer populations), whereas this genomic component became more prominent in later NFs, particularly since the Middle Neolithic (18, 19). This temporal increase in HG ancestry was recently shown to be more consistent with locally increasing rates of gene flow between HGs and NFs at successive stages of the Continental expansion than with the gradual accumulation of HG ancestry under a constant admixture rate (20). Despite subsequent demographic and migratory events, notably during the Bronze Age, present-day Europeans retain a proportion of hunter-gatherer ancestry in their genomes, with considerable heterogeneity among regions (7, 14). Substantial geographic variation in HG ancestry has been documented across Europe, notably along an axis extending approximately from the Baltic Sea to the Balkans, reflecting contrasting Neolithization dynamics on either side of this divide, with more extensive replacement of HGs by migrating NFs to the west (7). Farther north, ancient genomic studies have revealed a complex Neolithic transition in the Baltic region and Scandinavia, characterized by the persistence of HG populations, followed by substantial population turnovers with admixture associated with the arrival of farming (7, 21, 22). However, most studies investigating spatial variation in HG ancestry among farming populations either focused on local patterns (19, 23) or compared a limited number of specific regions (24, 25). Consequently, large-scale patterns of HG ancestry along the routes of Neolithic expansion, and the demographic processes underlying these patterns, remain poorly understood.

In a recent study, our group investigated the mechanisms of dispersal and admixture along the Continental route of the European Neolithic transition using spatially explicit simulations and paleogenomics data (20). We used pseudo-haploid nucleotide diversity as a summary statistic to quantify patterns of gene flow between HGs and NFs, based on 87 high-quality paleogenomes specifically selected for demographic inferences. Our analyses revealed that a temporal increase in the rate of admixture between HGs and NF populations is compatible with the observed data. It suggests that, over successive generations, more HGs were increasingly incorporated into farming communities, adopted farming practices, or formed mixed unions whose descendants became part of NF populations. In contrast, spatial variation in admixture rates along the Continental route remained unresolved, despite previous studies suggesting higher levels of HG admixture in northern Europe than in southern Europe (26, 27). While our Bayesian inference framework proved powerful for detecting temporal dynamics, the dataset used in that study, which prioritized genomic quality over spatial coverage, was less suited to investigating spatial variation in admixture rates.

In the present study, we therefore assessed spatial variation in admixture rates using paleogenomic data with broader geographic coverage and finer spatial resolution, while relaxing the requirements for genomic quality. To accommodate a larger number of individuals, we adapted our previous approach by decomposing genomic information into ancestry components. This allowed us to analyze genomic information from 335 published NF individuals distributed along the Continental route and to estimate their levels of HG ancestry. We then performed spatially explicit simulations under alternative scenarios of spatiotemporal variation in admixture rates with the software SPLATCHE3 (28). Finally, we used Approximate Bayesian Computations (ABC, 29) to formally compare these scenarios and estimate key associated demographic parameters.

## Results

### Observed spatiotemporal patterns of HG ancestry

We first characterized the spatiotemporal variation in HG ancestry among Neolithic farmers, by estimating *f*4-ratios, using a dataset of 335 paleogenomes in 170 NF sampling locations. HG ancestry proportions were fitted to a linear model using the geographic coordinates of each sampling location and the mean sample age (in 25-year increment generations) as explanatory variables.

The mean estimated HG ancestry in NFs was 20.43% (standard deviation = 0.134). A linear model, which included statistically significant latitudinal, longitudinal, and temporal effects, was fitted to the observed data and revealed significant spatial and temporal gradients in HG ancestry (Table 1). The predictor variables of the model explained ∼40% of the variance in HG ancestry (*R^2^* = 0.401). HG ancestry increased with latitude and decreased with longitude, indicating an overall increase in HG ancestry from Southeastern to Northwestern Europe along the continental route. HG ancestry also increased over time, with later NFs carrying higher levels of HG ancestry than earlier ones. The latitudinal, longitudinal, and temporal effects were statistically significant. These spatial and temporal gradients in HG ancestry may arise through several mechanisms. Spatial gradients along the axis of an expanding population could result from: (1) demographic and migratory processes associated with allele surfing (30); (2) spatial variation in admixture rates (26); and (3) differential selective pressures acting on specific genomic components. Similarly, the temporal increase in HG ancestry could result from: (1) the gradual accumulation of genomic components under a constant admixture rate; (2) an increase in the frequency of admixture over time (20); or (3) selection favoring HG-derived genomic components in NFs. Although natural selection has been shown to favor specific HG- or NF-derived genomic regions following admixture (31, 32), in the absence of a clear mechanism by which selection would specifically target the HG genomic component as a whole, rather than a limited number of loci, we focused on the first two explanations (i.e. the constant admixture and the temporally increasing admixture rate). We therefore compared alternative demographic scenarios to determine whether the observed spatiotemporal patterns of HG ancestry could be explained by the dynamics of admixture between HGs and NFs without invoking selection.

**Table 1.** Linear model describing levels of hunter-gatherer (HG) ancestry in Neolithic farmers (NF). The linear model coefficients (in bold) were used as summary statistics for the ABC analyses, together with the mean HG ancestry (0.2043). The coefficient of determination (*R^2^* = 0.401) indicates the proportion of variance explained by the predictor variables. The model was specified in R using the lm() function as follows: log(*α_f4_*) ∼ latitude + longitude + generation, where *α_f4_* is the proportion of HG ancestry in the sample.

| Variable | **Coefficient Estimate** | Standard Error | *p*-value |
|---|---|---|---|
| Intercept | **-13.68** | 1.481 | <0.0001 |
| Latitude | **0.0372** | 0.0175 | 0.0345 |
| Longitude | **-0.0208** | 0.0057 | 0.0004 |
| Generation | **0.00765** | 0.0011 | <0.0001 |

### Comparison of the six demographic scenarios

We investigated if the admixture rate between HGs and NFs varied across space and time by performing spatially explicit simulations of paleogenomic data under six alternative scenarios (named AM1-AM6). These scenarios differed in whether the admixture rates remained constant, increased or decreased through time and space (see Material and Methods for detailed description). We compared the scenarios using ABC (29) to identify the scenario(s) that best explained the observed data. As summary statistics, we used the mean HG ancestry across samples and the four coefficients of the linear model describing spatiotemporal variation in HG ancestry (intercept, latitude, longitude, and generation, Table 1).

We assessed the goodness of fit of each scenario using marginal density *p*-values, which evaluate the joint fit of all simulated summary statistics to their observed counterparts. Of the six scenarios, AM5 failed to reproduce the observed spatiotemporal pattern of HG ancestry in NFs across all tolerance levels (*δ* = 0.005, 0.01, and 0.03, corresponding to the proportions of simulations retained for ABC inference), with marginal density *p*-values below 0.05 (Table S1). AM2 and AM3 yielded a *p*-value above 0.05 only at a tolerance level of 0.03, while AM1 yielded a *p*-value above 0.05 at two tolerance levels (*δ* = 0.01 and 0.03). In contrast, AM4 and AM6 were compatible with the observed data across all tolerance levels, with marginal density *p*-values consistently above 0.05.

Additionally, we constructed a confusion matrix from simulations under all six scenarios to assess our ability to discriminate among them. The six scenarios were generally well differentiated, as shown by the confusion matrix (Fig. 1), with five of them having a probability of at least 86% of being correctly identified. AM6 showed the highest misclassification rate, consistent with it sharing features with several other scenarios. Misclassification among the other scenarios occurred primarily between models sharing the same spatial or temporal dynamics: AM1 was occasionally misclassified as AM3 or AM6, all of which assume a spatially constant admixture rate; AM2 as AM4, both of which assume a spatially increasing admixture rate; AM3 as AM4 or AM6, reflecting their shared temporal increase in admixture rate; AM4 as AM2 with which it shares a spatially increasing admixture rate or AM3 with which it shares a temporally increasing admixture rate. AM6 was most frequently misclassified as AM3, with which it shares a temporally increasing admixture rate, but was also occasionally misclassified as AM1. AM5 was the only scenario that was always classified correctly.

**Fig. 1.**
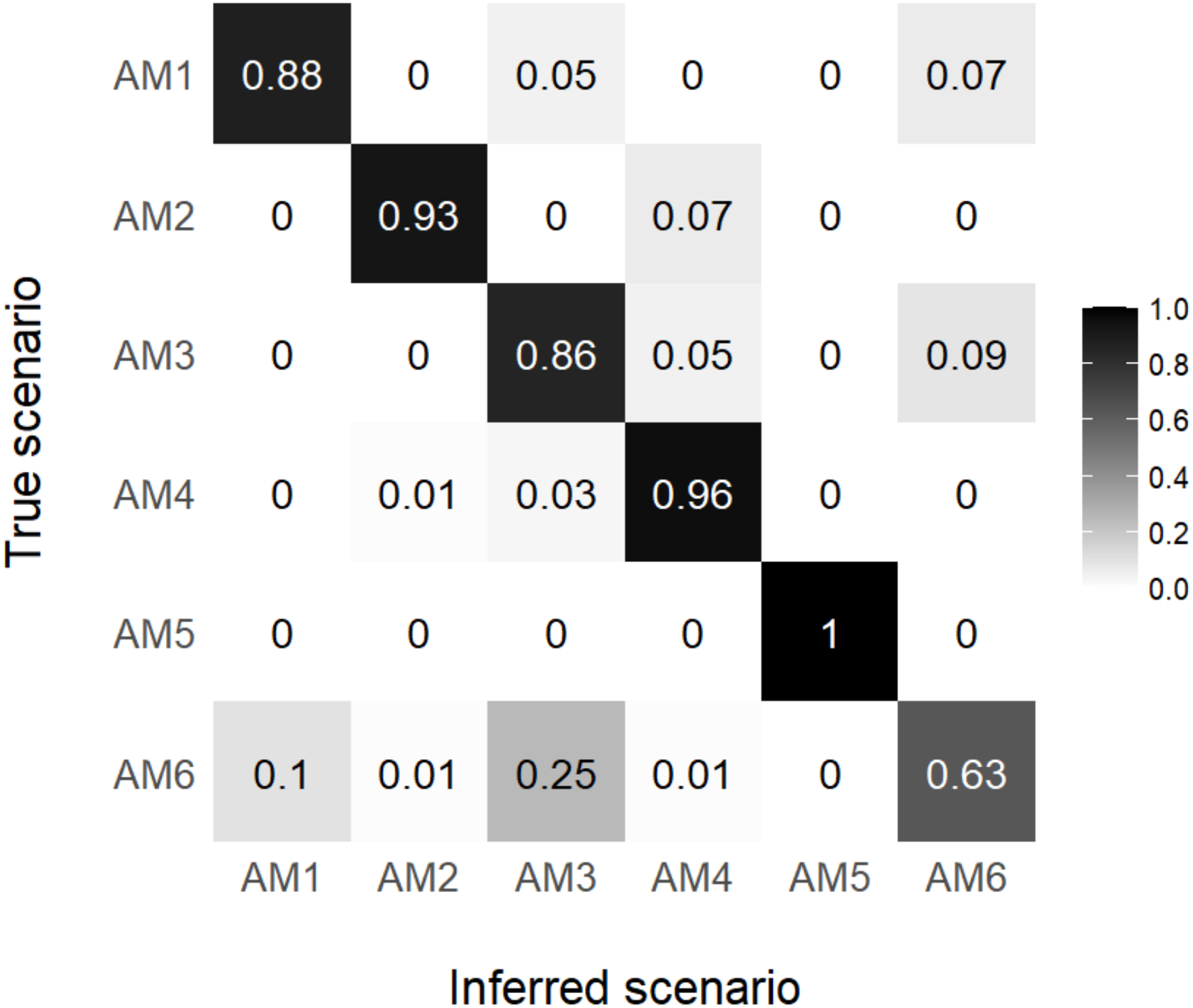
**Confusion matrix of the six investigated scenarios**. The analysis was performed using the abcrf R package, based on a random forest approach (81), with 2,000 trees and 160,000 simulations per scenario. Each row corresponds to simulations generated under a given scenario (the “true” scenario), whereas columns indicate the proportion of simulations assigned by the ABC procedure to each of the investigated scenarios (the “inferred” scenarios). A diagonal containing only values of 1.0 would indicate perfect discrimination among scenarios.

AM4 received by far the strongest support among the six investigated scenarios (Table S2), with a posterior probability of 100%. Under this scenario, admixture rates increase both locally through time and spatially along the expansion route. Thus, the observed levels and spatiotemporal variation in HG ancestry among NFs are best explained by a model in which admixture with HGs became increasingly frequent with the duration of local coexistence and expanded farther along the Continental route.

### Parameter estimation inferred from the most supported scenario

Using the simulations from AM4, the best-supported demographic scenario, we performed an ABC estimation of the model parameters. For each parameter, we estimated the 95% Highest Density Interval (HDI) for the posterior distribution and used its mode as a point estimate. The resulting posterior estimates are summarized in Table 2. Parameter estimation accuracy varied considerably among parameters. Overall, the estimation of demographic parameters showed limited precision, despite significant correlations between pseudo-observed and inferred values. We distinguished between two types of posterior distributions, hereafter referred to as the “demographic” and “molecular” posteriors. The demographic posterior corresponds to the distribution of parameter values among simulations that reproduced the full observed spatiotemporal dataset, i.e., the 160,000 simulations out of 220,000 that passed the demographic filter. The molecular posterior corresponds to the posterior distribution estimated by ABC from a fraction (*δ*) of the 160,000 simulations from the demographic posterior. Fig. 2 shows the prior, demographic posterior, and molecular posterior distributions for each parameter, together with the two-dimensional HDI for carrying capacities. In the text, we report parameter estimates obtained with δ = 0.01, while estimates obtained using the other two tolerance levels (*δ* = 0.005 and *δ* = 0.03) are provided in Table 2.

**Fig. 2.**
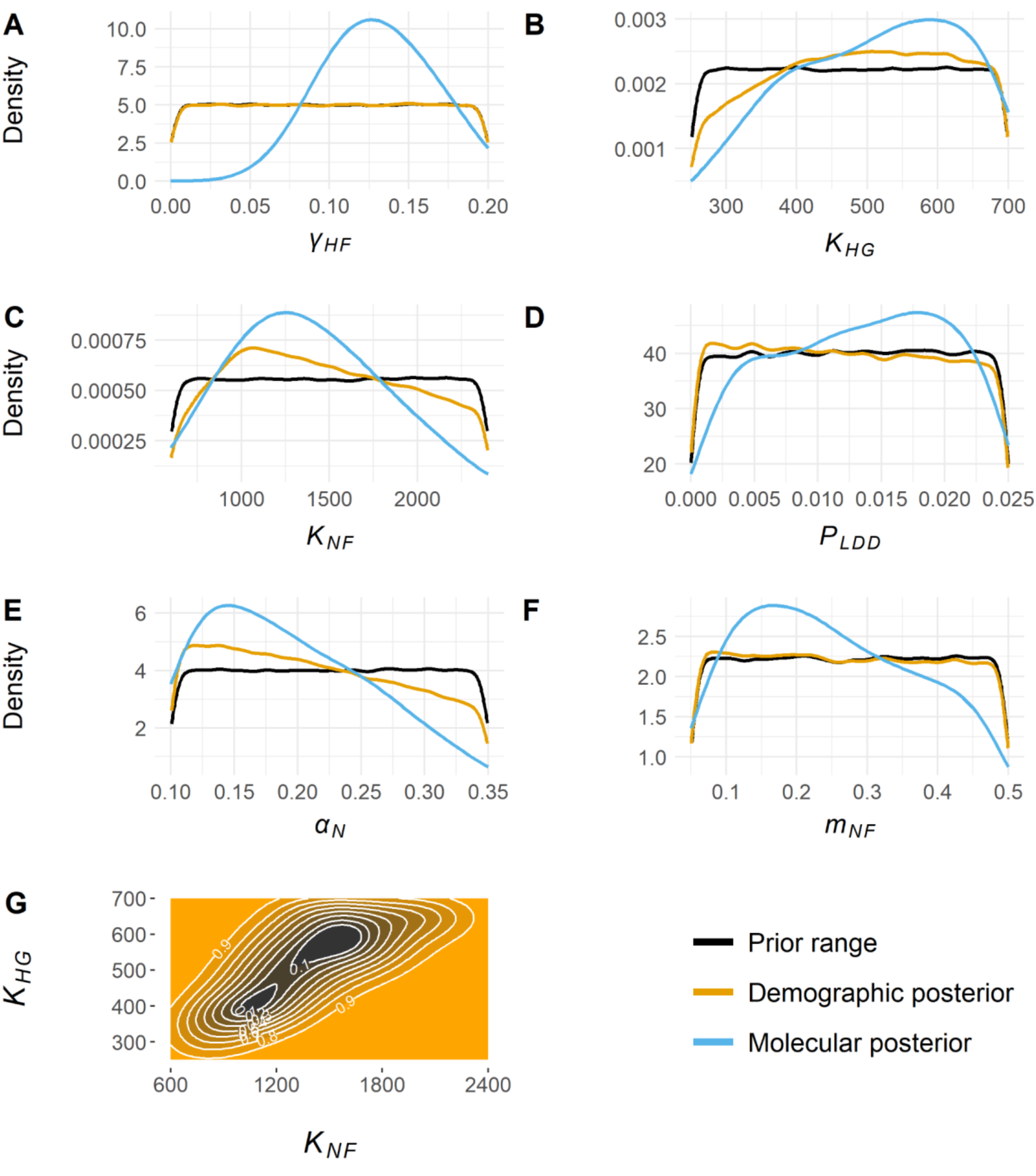
Distribution of estimated parameter values. In panels A-F, the black line represents the prior distribution, the orange line the “demographic” posterior distribution (i.e. the simulations that were able to reproduce the full observed dataset), and the blue line the “molecular” posterior distribution resulting from the ABC estimation. A) Admixture rate between HGs and NFs (*γ*); B) Carrying capacity of HGs (*K_HG_*); C) Carrying capacity of NFs (*K_NF_*); D) Proportion of NF migrations that are Long Distance Dispersals (P*_LDD_*); E) Competition coefficient (*α*); F) Migration rate of NFs (m*_NF_*); G) Two-dimensional posterior distribution of the carrying capacity of HGs (*K_HG_*) and of NFs (*K_NF_*). Orange indicates parameter combinations with the lower posterior probability, whereas black indicates combinations with higher posterior probability.

**Table 2.**
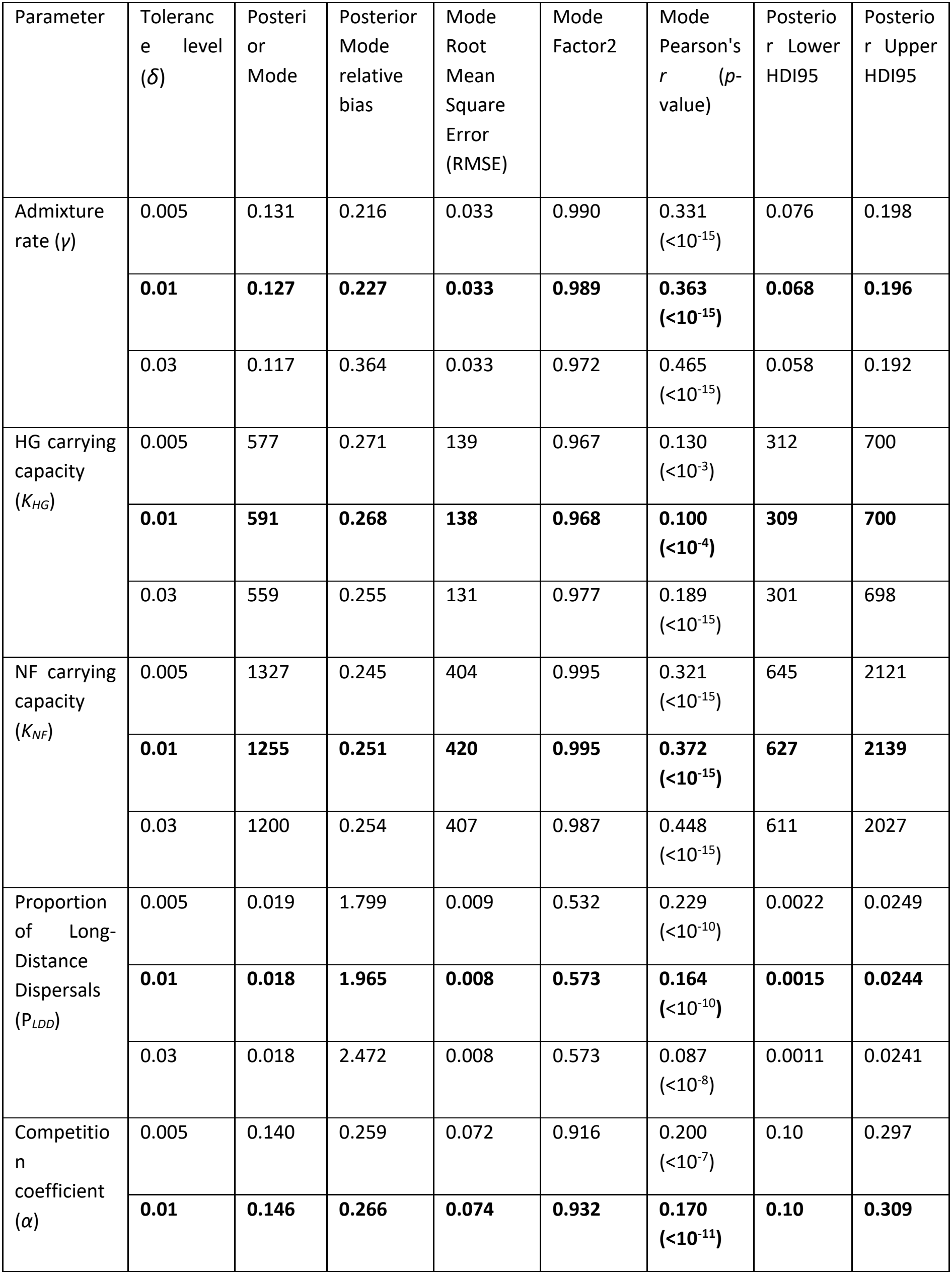
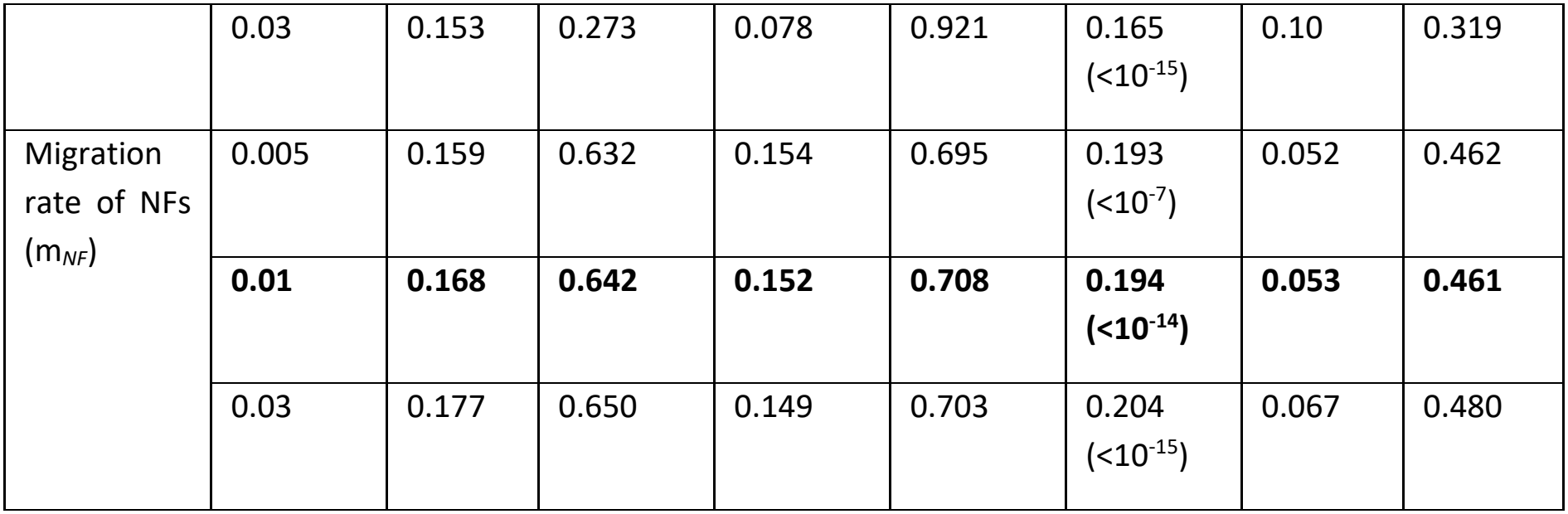
Characteristics of the posterior distributions of the parameters estimated under scenario AM4. Parameter estimation was performed with ABCtoolbox2 (82), based on 160,000 simulations and three tolerance levels (*δ*). Parameter estimates associated with the *δ* value presented and discussed in the main text are shown in bold. HG stands for Paleolithic hunter-gatherers and NF for Neolithic farmers.

The posterior distribution of the admixture rate (*γ*) indicates little support for low values, with a mode of 0.127 and a lower bound of ∼0.07 for the 95% HDI. The relative bias of the mode was 0.227, the RMSE was 0.033, and Factor2 was ∼0.99 and the correlation between simulated and inferred values was 0.363, indicating that the parameter could not be estimated with very high accuracy.

The posterior distributions of both HG and NF carrying capacities (*K*, expressed as number of haploid genome copies per deme) were shifted in opposite directions relative to their prior distribution, favoring higher values of *K_HG_* and lower values of *K_NF_*. Although the point estimates showed relatively modest biases, correlations between simulated and inferred values were weak to moderate but statistically significant, indicating limited accuracy in estimating both parameters independently. The posterior modes were 591 haploid genome copies per deme for HGs and 1,255 for NFs. The joint posterior distribution (Fig. 2G) further revealed a positive association between *K_HG_* and *K_NF_*. Using MCMC to sample from this joint posterior distribution, we obtained a posterior mean of 2.74 for the ratio of carrying capacities (*K_NF_* / *K_HG_*), with a 95% HDI of 1.53–4.23.

The proportion of long-distance dispersal (LDD) could not be estimated accurately, as indicated by the high relative bias of the mode (∼1.97) and low correlation between simulated and inferred values. Accordingly, the posterior distribution remained broad relative to the prior. Nevertheless, its 95% HDI excluded zero, suggesting support for a non-zero contribution of LDD. More importantly, simulations without LDD failed to reproduce the observed ancestry gradient, with their fit to the observed data rejected at all three tolerance levels (*p*-value < 10⁻⁵). Thus, although the magnitude of LDD could not be estimated precisely, the data strongly support a contribution of at least rare LDD events to the emergence of the observed HG ancestry gradient.

The competition coefficient was estimated to range from 0.10 to 0.309, with a posterior distribution shifted toward lower values. The mode is ∼0.15 and characterized by low relative bias. The correlation between simulated and inferred values was statistically significant but modest, indicating that the parameter was informative but could not be estimated with high accuracy.

## Discussion

We estimated that Neolithic farmers (NFs) derived on average ∼20% of their ancestry from pre-Neolithic hunter-gatherers (HGs), consistent with previous estimates for Middle Neolithic populations across Europe (19, 23, 33). More importantly, we identified significant spatial and temporal gradients in HG ancestry, higher proportions of HG ancestry towards the northwest along the Continental route and in later Neolithic populations. Using spatially explicit simulations, we show that these spatiotemporal patterns cannot be explained by a uniform range expansion, but instead are best explained by admixture rates that increased both spatially, as farmers expanded farther along the Continental route, and locally through time. These findings identify increasing admixture as a demographic process plausibly underlying the observed variation in HG ancestry, suggesting that interactions between NFs and HGs became progressively more frequent both over the course of local coexistence and as the Neolithic expansion advanced across Europe. By reproducing these ancestry patterns, our modeling framework further allowed us to infer broad estimates for key demographic parameters underlying this Neolithic expansion.

### Admixture between HGs and NFs increased along a south-east to north-west axis

Although previous paleogenomic studies have documented geographic variation in HG ancestry across Neolithic Europe, with lower proportions in southeastern Europe and higher proportions in western and northwestern populations (14, 19, 34), the demographic mechanisms underlying this pattern remained unclear. Our results suggest that the rate of admixture between HGs and NFs progressively increased from southeast to northwest as the Neolithic expansion advanced along the Continental route. This inference is strongly supported by our spatially explicit simulations, with the scenario incorporating spatially variable admixture (AM4) receiving stronger support than the corresponding scenario with a spatially constant admixture rate (AM3). While previous studies have shown that ancestry gradients can emerge through demographic processes associated with range expansion alone (35, 36), our results suggest that these processes do not adequately reproduce the observed pattern without spatial variation in admixture rates. This spatial increase in admixture rates provides a demographic explanation for geographic variation in HG ancestry previously documented in ancient European populations (33, 37) and may also have contributed to ancestry patterns observed in present-day Europeans (38, 39).

Several demographic, ecological, and economic factors may have contributed to this spatial increase in admixture. HG population densities have been suggested to have been higher in Central and Northern Europe (40, 41, but see 26), potentially providing incoming farmers with more opportunities for contact and admixture. In contrast, Mesolithic populations in the Balkans appear to have been relatively sparse and geographically concentrated (42), particularly along coasts and major rivers, although the uneven distribution of archaeological sites may partly reflect research biases (43). Ecological conditions may have reinforced differences along the Continental route. The expansion of dense temperate forests in the Balkans during the early Holocene reduced ungulate biomass (44) and, consequently, the carrying capacity of these environments for HG populations (43). By comparison, the more open environments of Central and Northern Europe may have supported larger and more persistent HG populations (40). Early farmers expanding through the Balkans may therefore have encountered fewer local foragers, limiting opportunities for admixture. Furthermore, climatic conditions at higher latitudes, less favorable to crops originating in southwestern Asia, may have slowed the spread of farming and prolonged interactions between incoming farmers and local HGs (26).

Taken together, these factors could have produced more limited farmer–forager admixture in the Balkans and increasingly more frequent admixture as farming populations expanded into Central and Northern Europe. Our results suggest that the resulting geographic gradient in HG ancestry reflects not only differences in the duration of local coexistence, but also a spatial increase in the underlying rate of admixture between farmers and hunter-gatherers. However, our study focuses on the Continental route and does not encompass other regions of Europe, including the western Mediterranean coast, the Atlantic coast, the Baltic region, and Scandinavia, where interactions and admixture dynamics between NFs and HGs may have followed different trajectories (7, 23, 33, 41).

### Admixture was more frequent in later generations

In addition to the spatial gradient, our analysis supports a temporal increase in admixture between HGs and NFs, consistent with our previous study based on a smaller dataset of higher-quality paleogenomes and different molecular summary statistics (20). The only two scenarios which consistently fit the observed data, across all tolerance levels, were models incorporating progressively increasing admixture over time (AM4 and AM6). These results suggest that interactions between HGs and NFs intensified locally at each stage of the Neolithic progression.

This temporal pattern provides a potential demographic explanation for the well-documented resurgence of HG ancestry in later Neolithic populations (18, 19, 45). Initially low admixture rates may have been insufficient to generate substantial HG ancestry in farming populations, whereas the cumulative effect of increasingly frequent admixture would have led to a gradual rise in HG ancestry during the Middle and Late Neolithic. Our results are therefore consistent with previous paleogenomic studies reporting lower HG ancestry in Early Neolithic populations than in later groups (18, 19, 46), while additionally identifying increasing admixture rates as a plausible mechanism underlying this pattern.

The inferred temporal increase in admixture is also consistent with our previous work based on nucleotide diversity patterns (20). One possible explanation is that early NFs rapidly settled in areas favorable for agriculture and initially remained relatively separated, both spatially and culturally, from HGs (1, 9, 47), limiting opportunities for admixture. As farming populations became established, interactions with local HGs groups may have intensified, leading to progressively greater genetic exchange. Although we modeled a gradual increase in admixture for simplicity, the actual dynamics were likely heterogeneous through time and space and may have involved discrete episodes of increased contact. For example, the Linear Pottery culture (Linearbandkeramik, LBK) population decline around 7,000 YBP (48, 49) could have influenced interactions between HG and farming populations, potentially contributing to increased HG ancestry in subsequent farming groups. More broadly, this delayed admixture pattern is also compatible with the emergence of the proposed “secondary Neolithic” cultures, interpreted as reflecting the later adoption of Neolithic practices by forager populations (50). However, our model cannot identify the specific cultural processes or ecological, economic, and climatic factors responsible for the inferred increase in admixture (e.g. 10, 48). Nor can it determine whether intensified interactions between foragers and farmers facilitated the broader adoption of Neolithic practices, as proposed by frontier-expansion frameworks such as Zvelebil’s three-stage “availability” model (51).

### Population dynamics along the continental route

In addition to supporting an admixture rate that increased both from Southeast to Northwest Europe and through time, our best-supported model suggests that the Neolithic expansion of NFs was driven primarily by demic diffusion, accompanied by sporadic long-distance dispersal events. The model further indicates that coexistence between NFs and HGs was characterized by relatively limited interpopulation competition, potentially reflecting spatial or ecological partitioning, and that NF carrying capacity was approximately three times larger than that of HGs.

These key demographic parameter estimates are broadly consistent with previous inferences obtained using similar spatially explicit simulation models but on a smaller dataset of higher-quality paleogenomes and different molecular summary statistics (20), with partially overlapping HDIs for all parameters. Although the parameters are estimated with relatively broad uncertainty, this overall concordance suggests that the inferred demographic patterns are robust to differences in data type and resolution, whether based on fewer samples with higher molecular resolution (20) or a larger dataset with lower molecular resolution.

For instance, the competition coefficient estimated here under a Lotka-Volterra model (0.15) is slightly lower than the value of 0.20 inferred by Tsoupas *et al*. (20). Although this parameter cannot be directly translated into a specific intensity or type of interaction between the two populations, its relatively low value indicates that competition between HGs and NFs was substantially weaker than competition within each population. Such weak interpopulation competition is consistent with partial spatial or ecological segregation, potentially reflecting the preferential settlement of early NFs in areas that were sparsely inhabited or unoccupied by HGs (9). Within our simulation framework, relatively weak interpopulation competition appears necessary to reproduce the prolonged coexistence of HGs and NFs documented in several regions (23, 47).

The estimated carrying capacity ratio of ∼2.7 in favor of NFs relative to HGs is lower than the ratio of ∼5 inferred by Tsoupas *et al.* (20), although the 95% HDI of the two estimates overlaps. Both ratios are substantially smaller than the 10- to 30-fold differences commonly assumed in earlier simulation studies of the Neolithic transition (15, 35, 52, 53). This estimate is of the same order of magnitude as the ratio of effective size estimated from runs of homozygosity in HG and NF genomes (54). Interestingly, Marchi *et al.* (55) inferred larger effective population sizes for HGs than for early NFs, despite archaeological evidence for substantially larger census sizes among farming populations. They suggested that this apparent discrepancy could reflect differences in population structure and connectivity, with high mobility and long-distance gene flow among HG groups increasing their effective population size, whereas greater sedentism and subdivision among farming communities may have enhanced genetic drift. This result is not necessarily at odds with our inference of a higher carrying capacity for NF demes, as the local carrying capacities estimated in our spatially explicit model are related but not equivalent to effective population sizes inferred from genome-wide patterns of genetic drift. More generally, because effective population size and related model parameters depend not only on census size but also on population structure, connectivity, and demographic history (56), our inferred NF/HG ratio should not be interpreted directly as a ratio of census population sizes.

The HG ancestry gradient did not allow us to accurately estimate the proportion of migration events occurring through LDD. However, having at least some rare events of LDD better describes the expansion of NFs into Europe, in line with our previous study (20). These results suggest that sporadic LDD contributed to the Neolithic expansion, while most migration occurred over short distances.

The only parameter for which the estimate differs substantially from our previous analysis based on an alternative paleogenomic dataset is the admixture rate, which is higher here (∼13%) than in Tsoupas et al. (20). However, we place greater confidence in the estimate obtained in the present study for several reasons. First, in Tsoupas *et al*. (20), this parameter was estimated with little accuracy (relative bias = 4.38), likely because of the small number of HG samples and their restricted geographic distribution in the northern part of the Continental route. In contrast, the admixture rate inferred here is estimated more accurately (relative bias = 0.227), as each of the 170 Neolithic samples distributed along the continental route potentially carries information about genetic exchanges between the two populations.

Within our framework, the estimated maximum admixture rate parameter (*γ* ≈ 0.13) represents the proportion of realized gene flow from HG into NF populations resulting from contacts between them. Although this estimate is higher than estimates reported in previous studies (55, 57, 58), direct comparisons should be made with caution because the parameters do not necessarily represent the same demographic quantity. In our model, this value corresponds to the maximum admixture rate reached towards the end of the cohabitation period, whereas previous studies estimated either the average admixture rates or the proportion of HG ancestry incorporated into early farming populations. More broadly, these results highlight the complementarity of different paleogenomic simulation approaches. Analyses based on smaller datasets with high genomic resolution and those relying on larger datasets with lower genomic resolution can provide distinct but complementary insights into past demographic processes.

### Model limitations

Although our modelling framework represents a step toward incorporating non-uniform demographic processes of the Neolithic expansion by allowing admixture rates between HGs and NFs to vary in space and time, the six scenarios investigated here remain simplified representations of the much more complex demographic history of the European Neolithic. Our primary objective was to evaluate the plausibility of alternative models of spatiotemporal admixture between HGs and NFs while limiting additional sources of variation that could obscure comparisons among scenarios.

To reduce complexity in the inference process, several demographic parameters were kept constant across simulations. In particular, we assumed stable carrying capacities for both HGs and NFs throughout the investigated period, thereby ignoring the substantial demographic fluctuations documented during the Neolithic (49, 59–62). Similarly, the landscape was modelled as uniformly suitable for occupation by both populations, without accounting for the possibility that HGs and NFs preferentially occupied or exploited different environments and territories (43, 63–65). Finally, by assuming spatially uniform and temporally constant migration rates, our simulations did not account for documented arrhythmias in the pace of the Neolithic expansion (66), potentially faster dispersal along coastlines and river corridors (67), or slower diffusion across geomorphological barriers such as mountain ranges. Future developments of the model could therefore incorporate temporal fluctuation in population size, environmentally structured occupation patterns, higher migration rates for HGs than for NFs, and landscape-dependent dispersal rates.

## Conclusion

By analyzing the spatiotemporal distribution of HG genomic ancestry in Neolithic farmers, we showed that admixture between HGs and NFs increased progressively both through time and along the Continental expansion route. These findings provide a demographic explanation for the geographic and temporal increase in HG ancestry observed across Neolithic Europe and highlight the importance of explicitly accounting for spatial processes when interpreting paleogenomic patterns. More broadly, our study illustrates how spatially explicit modelling of spatiotemporal ancestry patterns can move beyond their description to infer the demographic processes that generated them.

## Material and Methods

### Dataset

We retrieved paleogenomic data from the Allen Ancient DNA Resource database (AADR v50.0, (68)). During initial filtering, we excluded genomes showing evidence of potential contamination based on the “contamLD” annotation provided in AADR (69). Specifically, we removed entries flagged as “contamLD_warning”, “Model_Misspecified”, or “Very_High_Contamination”, as well as entries containing the term “contam” or “possible.contam” in their “GroupID” annotation. Individuals lacking geographical coordinates were also excluded. For individuals represented by multiple genome versions, we retained the version with the most SNPs.

As our study focused on the Neolithic transition in Europe, we retained only individuals classified as Neolithic/Chalcolithic farmers (NFs). Individuals were assigned to this category based on their AADR GroupID or, when necessary, information provided in the original publication. We then restricted the dataset geographically to encompass the Continental route of the Neolithic expansion. We first retained individuals located north of 35°N and west of 30°E. We further excluded individuals located west of Paris (longitude < 2°), in Scandinavia (latitude > 55°), in Italy (longitude < 13.5° and latitude < 46°) and along the Adriatic coast (longitude < 18°E and latitude < 44°N).

The age of each individual was defined as the date in years before present (YBP) reported in the database, which corresponds either to the mean of the 95.4% calibrated radiocarbon confidence interval (CI) dating or to the midpoint of the archaeological date range. After filtering, the dataset consisted of 447 NF genomes. These were subsequently grouped according to their ages and geographic coordinates (see below), resulting in 252 groups, for which the mean HG ancestry was computed (see below).

### Estimation of HG ancestry in NFs

We estimated the proportion of HG ancestry in NF genomes using *f*4-ratios (*α_f4_*), described by Reich, *et al*. (70). The *α_f4_* statistic is calculated as the ratio of two *f*4-statistics with the formula *α_f4_*= *f*4(A, O, X, C)/*f*4(A, O, B, C), and estimates the proportion of ancestry in a test genome (X) derived from population B, relative to a sister population C. In this framework, A is a sister population of B, and O is an outgroup population. As reference European HGs we used the Loschbour and KO1 genomes (A and B respectively) and as the outgroup (O) we used genomes from the Mbuti population, following Cassidy *et al*. (71). As an unadmixed sister population of the tested population (C) we used Anatolian NFs by combining the genomes used in two previous studies (19, 24). We removed two potentially contaminated genomes (Version IDs: I0724_published and I0727_published). The Version IDs of all reference genomes used to estimate the *f*4-ratios are provided in Supplementary File S1.

The *f*4-ratio for each of the 252 groups of genomes was estimated with the R package ADMIXTOOLS2 (72). Following estimation, we excluded genome groups with non-significant *f*4-ratios (|Z| < 3), resulting in a final dataset of 170 groups comprising a total of 335 NF genomes. The sampling locations of these 170 groups are shown in Fig. S1 while information on the 335 individual genomes is provided in Supplementary File S1.

### Spatially explicit simulations

The simulations of the Neolithic transition along the Continental route were performed using the spatially explicit simulator SPLATCHE3 (available in https://zenodo.org/records/21829168) (28). In SPLATCHE3, the geographic study area is represented by an ASCII map divided into cells. Each cell contains two demes, corresponding to two superimposed population layers, each with its own demographic characteristics. The populations in each layer interact according to predefined parameters.

Each simulation consists of a forward-in-time demographic simulation with discrete generations, followed by a backward-in-time coalescent simulation that generates molecular data for samples from user-defined locations and times, as defined by the user. In the present study, the two simulated populations corresponded to HG and NFs. At the end of each simulation, SPLATCHE3 outputs the proportion of genetic loci in each sample that originated from HGs, which can be directly compared with the estimated *f*4-ratio estimated for the corresponding observed sample (73). We therefore used this simulated proportion as the counterpart of the HG ancestry estimated from the observed dataset. Although *f*4-ratios provide estimates of ancestry proportions rather than direct measurements, this comparison assumes that the reference populations adequately represent the ancestral HG and NF populations involved in admixture.

Our simulations used a map of western Eurasia, including the Near East and North Africa, divided into 75 × 47 cells of 100 × 100 km. The coordinates of the observed dataset were transformed into the WGS84 Plate Carree projection using the proj4 R package (74). Time was measured in generations of 25 years, corresponding to the estimated mean human generation interval around 6,500 YBP (75). We simulated 1,600 generations, corresponding to a starting time of ∼40,000 YBP, to approximate the onset of modern human migration into Europe (76). The mean estimated ages of the observed individuals (Supplementary File S1) were converted to the number of generations elapsed since the start of the simulation (Generation 0).

Among the 447 genomes retained from the AADR database, individuals falling within the same deme (100×100 km) and corresponding to the same generation (25 years intervals) were grouped for *f*4-ratio estimation. This resulted in 252 groups, of which 170 showed significant HG ancestry based on their Z-score (see above) and were retained for subsequent analyses, comprising a total of 335 genomes. Hereafter, we refer to these groups of genomes as “samples” and to their *f*4-ratios as “HG ancestry”.

In addition to the 335 NF genomes, seven HG genomes were also simulated. These were not used in the inference analyses but were used as a “demographic” filter to assess the plausibility of individual simulations, following Rio *et al.* (73). Failure to sample any of these HG genomes in a given simulation indicated that HGs had gone extinct too early for that simulation to reproduce the temporal distribution of HGs in the observed dataset; such simulations were therefore excluded. Information on the simulated HG genomes, which correspond to published HG genomes included in AADR database, is presented in Supplementary File S1.

During the initial phase of the simulations, the competitive interactions between the two simulated populations were modeled using a Lotka-Volterra competition model (77, 78), with symmetric competition between HGs and NFs, governed by the competition coefficient (*α*). At generation 1,381 (∼5,500 YBP) the competition regime was changed to density-dependent competition to ensure the disappearance of HGs by the end of the Neolithic and avoid unnecessary computational time.

In each cell of the simulated map, gene flow occurred unidirectionally from HGs to NFs using the SPLATCHE3 assimilation model (28). Gene flow was regulated by the admixture rate *γ*, which represents the fraction of contacts between HG and NF in each generation that resulted in admixture. This framework does not distinguish among gene flow resulting from the adoption of agriculture by HGs, the assimilation of HGs into farming populations, or reproduction between individuals from the two populations resulting in offspring assigned to the NF population.

The prior distributions for *α* and the other parameters allowed to vary among simulations are presented in Table S3 and were based on estimates from Tsoupas *et al.* (20), with the ranges for *K_HG_*, *K_NF_*, and *α* being extended, as preliminary simulations showed that wider prior distributions could be explored. The prior distribution of *γ* ranged from 0 to 0.2, following Silva *et al*. (58). The cohabitation time between HGs and NFs, whose value in each simulation depended on the values of the other parameters, was estimated as described in Tsoupas *et al.* (20).

For each genome, we simulated 50 independent SNPs to estimate HG ancestry proportions, following a previous recommendation (73) to balance statistical accuracy and computational cost.

### Investigated demographic scenarios with differing admixture models

As the main goal of our study was to investigate spatial and temporal heterogeneity in the admixture rate between HGs and NFs along the Continental route, we simulated six scenarios, differing in the spatial and/or temporal dynamics of admixture. These scenarios (named AM1 to AM6) were adapted from our previous study (20). In all scenarios, *γ* is the admixture rate at time *t* after NF colonization of a deme, and *γ_i_* represents the admixture rate in deme (or spatial zone) *i* along the axis from Anatolia to Central Europe. For scenarios in which *γ* varies spatially, the region extending from Anatolia to Central Europe was divided into 10 zones. During the simulations, the *γ_i_* in each zone was set to a specific fraction of the maximum value *γ*, and either increased or decreased between successive zones, depending on the scenario (see below).

The scenarios were defined as follows:

1. AM1. Constant admixture rate through time and space. The admixture rate remained constant across the entire geographical area (*γ_i+1_* = *γ_i_* = *γ*), and throughout the period of interaction between HGs and NFs (*γ_t+1_* = *γ_t_*). Scenario AM1 was used as the reference scenario.
2. AM2. Spatially increasing admixture rate. In this scenario, the admixture rate remained constant through time (*γ_t+1_* = *γ_t_*), but increases progressively along the Continental route, from Anatolia, where *γ_i_* = 0.1*γ*, toward Central Europe, where *γ_i_* = *γ*, (with *γ_i+1_* = *γ_i_* + 0.1*γ*).
3. AM3. Temporally increasing admixture rate. In this scenario, the admixture rate was initially zero in each deme. Following colonization of a deme by NFs, *γ_t_* increased progressively at a rate *γ_inc_* per generation (*γ_t+1_* = *γ_t_* + *γ_inc_*) until reaching the maximum value *γ* at the end of the local cohabitation period between HGs and NFs. The maximum admixture rate *γ* was spatially constant across all demes (*γ_i+1_* = *γ_i_*).
4. AM4. Spatially and temporally increasing admixture rate. In this combined scenario, the admixture rate increased both spatially and temporally. Spatially, the maximum local admixture rate *γ_i_* increased with distance from Anatolia (*γ_i+1_* = *γ_i_* + 0.1*γ*), from *γ_i_* = 0.1*γ* in the southeast to *γ_i_* = *γ* in the northwest. Temporally, the admixture rate was initially zero in each deme and progressively increased during local HG–NF cohabitation (*γ_t+1_*= *γ_t_* + *γ_inc_*) until reaching the local maximum *γ_i_* at the end of the cohabitation period. Thus, AM4 combines the spatial gradient of AM2 with the temporal increase of AM3.
5. AM5. Spatially decreasing admixture rate. In this scenario, the admixture rate remained constant over time (*γ_t+1_*= *γ_t_*) but decreased progressively along the Continental route, from Anatolia (*γ_i_* =*γ*) to Central Europe (*γ_i+1_* = *γ_i_* -0.1*γ*). AM5 therefore represents the reverse spatial gradient of AM2.
6. AM6. Variable duration of admixture rate increase. In this scenario, the admixture rate increased locally over a variable period *t_inc_* following the onset of HG–NF cohabitation. During this period, *γ_t_* increased with each successive generation *t* until reaching its local maximum at *t*=*t_inc_* (*γ_tinc_*= *γ_i_*), after which it remained constant. The duration *t_inc_* was defined as a variable proportion of the local HG–NF cohabitation period. In addition, the model included two spatial admixture zones, with potentially different maximum admixture rates (*γ_S_* and *γ_N_*). As a result, the admixture rate could remain spatially constant (*γ_N_* = *γ_S_*), increase toward the northwest (*γ_N_* > *γ_S_*), or decrease toward the northwest (*γ_N_* < *γ_S_*). Similarly, depending on *t_inc_*, admixture could remain constant or increase locally through time. AM6 therefore allows greater flexibility in both the magnitude and duration of the temporal increase in admixture than the preceding scenarios.

In total, we performed 220,000 simulations for each scenario (AM1-AM6), of which approximately 160,000 per scenario passed the demographic filter and were retained for subsequent analyses, yielding approximately 960,000 simulations in total. Simulations were excluded when they failed to reproduce all observed samples at the corresponding generation, geographic location, and population layer (see demographic filter above).

### Summary statistics

To compare the scenarios and perform parameter inference, we summarized the spatiotemporal pattern of HG ancestry in NFs using a linear model. Specifically, we fitted the logarithm of HG ancestry in the observed NF samples as a function of the latitude, longitude, and simulated generation (log(*α_f4_*) ∼ latitude + longitude + generation). HG ancestry was log-transformed to improve the normality of the model residuals. Although the three explanatory variables were correlated (Table S4), we retained all three because their Variance Inflation Factors (VIFs) were low, indicating limited coefficient variance increase due to this collinearity (latitude VIF=1.2, longitude VIF=1.15, generation VIF=1.16). For the subsequent ABC analyses, we used five summary statistics: the mean HG ancestry in NFs (observed value = 0.2043) and the intercept and three regression coefficients of the linear model (Table 1). These statistics capture complementary features of the data: mean HG ancestry reflects the overall magnitude of admixture, whereas the regression coefficients summarize its spatial and temporal gradients. Together, they therefore provide information on both the overall level and the spatiotemporal structure of HG ancestry. To assess the robustness of the HG ancestry gradients to the choice of filtering criteria, we recalculated the observed statistics using two alternative datasets: One retaining only samples whose *f*4-ratio had |Z| < 1, and the other retaining only genomes with at least 100,000 SNPs, regardless of the estimated Z score (Table S5). The resulting linear models showed that the direction of the HG ancestry gradients remained unchanged under both alternative filtering criteria.

We also evaluated whether accounting for spatial autocorrelation improved the fit of the model. Based on the Akaike information criterion (AIC, 79) a linear model was preferred over a linear mixed model (LMM) incorporating linear spatial autocorrelation (80), with AIC values of 204.8 and 215.2, respectively. We did not use the HG ancestry value of each individual sample as summary statistics, because our objective was to characterize the underlying spatiotemporal ancestry gradient and assess how this pattern could inform inference about population movements and admixture dynamics.

### ABC Model choice and parameter estimation

We compared the six admixture scenarios to identify the model that best reproduced the observed pattern of HG ancestry. As summary statistics, for both the model choice and the parameter estimation, we used the mean HG ancestry and the coefficients of the linear model described earlier (Table 1). Model choice was performed using the ABC approach (29) implemented in the abcrf R package (81). This approach uses a random forest algorithm to select the most probable scenario and then estimates its posterior probability. This package was chosen because of its high discriminative power and relatively low simulation requirement (81). The random forest consisted of 2,000 trees, as increasing the number of trees did not further decrease the misclassification error. Repeating the model choice procedure using the regression coefficients obtained under each of the two alternative filtering criteria (*f*4-ratio |Z| < 1 and genomes with at least 100,000 SNPs) as summary statistics did not alter the model choice results.

The same R package was used to construct a confusion matrix to assess the ability of the ABC random forest to discriminate among the six scenarios. Simulations from each scenario were successively treated as pseudo-observed datasets for model choice, and each simulation was assigned to the scenario selected by the algorithm. The confusion matrix reports the proportion of simulations from each scenario that were assigned to each of the six competing scenarios.

Following model choice, we estimated the parameters of the best-supported scenario. Parameter estimation was based on the similarity between simulated and observed summary statistics using ABCtoolbox2 (82). ABCtoolbox2 computes the Euclidean distance between the simulated and observed summary statistics and retains the fraction (*δ*) of simulations with the smallest distance. We used three tolerance levels (*δ*= 0.005, 0.01 and 0.03) to assess model fit and estimate parameters, corresponding to the retention of 800, 1,600 and 4,800 simulations respectively. For parameter estimation, we applied an ABC-GLM regression adjustment (83) to estimate each parameter’s posterior distribution. The fit of the best-supported scenario to the observed data was assessed using the marginal density *p*-value. Under the null hypothesis that the observed summary statistics are compatible with the fitted model, a *p*-value > 0.05 indicates that model fit cannot be rejected.

The parameters estimated were: 1) the admixture rate between HGs and NFs (*γ*); 2) the HG carrying capacity (*K_HG_*), expressed as the effective number of haploid gene copies per deme; 3) the NF carrying capacity (*K_NF_*), defined equivalently for NF; 4) the NF migration rate (m*_NF_*), defined as the proportion of individuals leaving a deme for neighboring demes at each generation; 5) the proportion (*P_LDD_*) of NF migration events corresponding to Long Distance Dispersal (LDD); 6) the competition coefficient (*α*). We additionally used ABCtoolbox2 to estimate a two-dimensional Highest Density Interval (HDI) of *K_HG_* and *K_NF_* and used Markov chain Monte Carlo (MCMC) to derive the posterior distribution of their ratio (*K_NF_*/*K_HG_*).

For each parameter, we compared the posterior distribution with its corresponding prior, and estimated the posterior mode, which was used as a point estimate, and 95% HDI. We evaluated the accuracy of parameter estimation by computing the relative bias and Root Mean Square Error (RMSE) of the posterior mode, as well as the Factor2 statistics. Additionally, we computed the Pearson correlation coefficient between the inferred posterior modes and the corresponding pseudo-observed values. To evaluate parameter recovery, the summary statistics from each retained simulation were successively treated as pseudo-observed values with known parameters, and posterior estimates were obtained from the remaining simulations using ABC. Relative bias was then calculated as: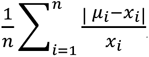, and the RMSE as: 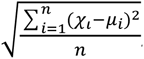, where *n* is the number of pseudo-observations, *xᵢ* the pseudo-observed parameter value, and *μᵢ* the corresponding posterior mode. Factor2 was defined as the proportion of posterior estimates (*μᵢ)* falling between 50% and 200% of the corresponding pseudo-observed parameter value (*xᵢ)*. We also calculated the average Pearson correlation coefficient (*r*) between all *μᵢ* and *xᵢ values*.

Following the model selection and parameter estimation, we performed an additional 220,000 simulations under scenario AM4 with the proportion of LDD events fixed to zero. We assessed the fit of these simulations to the observed data using the same three tolerance levels (*δ* = 0.005, 0.01, and 0.03) to determine whether a model without LDD could adequately reproduce the observed spatiotemporal pattern of HG ancestry.

## Acknowledgments

We thank E. Poloni and J. Desideri for their feedback on a previous version of the manuscript.

## Author contributions

Conceptualization: M.C. and A.T. Project administration: M.C. Data curation: A.T. Methodology: A.T., M.C. Formal analysis: A.T. Investigation: A.T. Software: A.T. and M.C. Visualization: A.T. Writing-Original draft: A.T. Writing-Review and Editing: A.T. and M.C. Resources: M.C. Validation: A.T. Supervision: M.C. Funding acquisition: M.C.

## Data and materials availability

All data needed to evaluate the conclusions in the paper are present in the paper and/or the Supplementary Materials. All genomes analyzed in this study were already published, and references are provided in Supplementary File S1. The used version of SPLATCHE3 is provided in the online free repository Zenodo.org (https://zenodo.org/records/21829168).

