## Supplementary Materials for "Spatial and temporal increase of Hunter-Gatherer–Farmer admixture along the Continental Neolithic route"

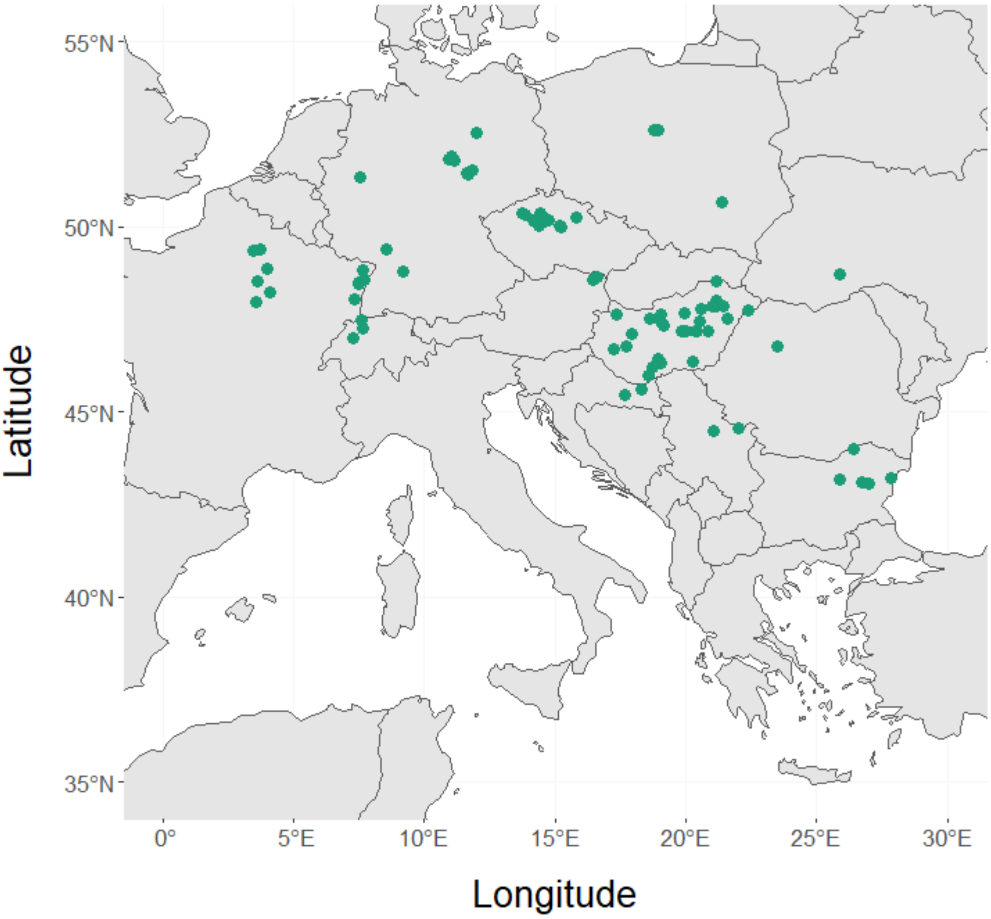


**Fig. S1. Geographic locations of the 170 samples included in the analysis.** The samples represent groups of Neolithic Farmer (NF) genomes, comprising 335 genomes in total.

**Table S1. Marginal posterior density *p*-values for the six investigated scenarios.** Calculations were performed with ABCtoolbox2 (1), using 160,000 simulations per scenario and three separate tolerance levels. Bold values indicate cases in which the fit of the scenario to the observed data cannot be rejected.

| Tolerance | AM1 | AM2 | AM3 | AM4 | AM5 | AM6 |
| --- | --- | --- | --- | --- | --- | --- |
| 0.005 | 0.016 | 0.025 | 0.000 | **0.920** | 0.014 | **0.104** |
| 0.01 | **0.128** | 0.023 | 0.001 | **0.950** | 0.015 | **0.192** |
| 0.03 | **0.082** | **0.062** | **0.089** | **0.991** | 0.010 | **0.242** |

**Table S2. Model choice among the six investigated scenarios.** Model choice was performed using the abcrf R package based on a random forest approach (2), with 2,000 trees and 160,000 simulations per scenario. Votes indicate the number of trees that selected each scenario as the most probable.

| AM1 votes | AM2 votes | AM3 votes | AM4 votes | AM5 votes | AM6 votes | Chosen scenario | Posterior probability of chosen scenario |
| --- | --- | --- | --- | --- | --- | --- | --- |
| 0 | 0 | 0 | 2000 | 0 | 0 | AM4 | 1.0 |

**Table S3. Model parameter values.** For constant parameters, the exact values are provided, whereas for parameters that vary among simulations, the prior ranges from which values are uniformly drawn are reported.

| Parameter | Value |
| --- | --- |
| Admixture rate ($\gamma$) * | 0-0.2 |
| Admixture rate in the Southeast Continental route ($\gamma_S$) † | 0-0.2 |
| Admixture rate in the Northwest Continental route ($\gamma_N$) † | 0-0.2 |
| Number of generations of $\gamma$ increase ($t_{inc}$) † | 1-320 |
| Carrying capacity of HGs ($K_{HG}$) | 250-700 |
| Carrying capacity of FAs ($K_{NF}$) | 600-2400 |
| Proportion of Long-Distance Dispersals ($P_{LDD}$) | 0-0.025 |
| LDD shape parameter ($\beta$) | 1.209 |
| LDD scale parameter ($\vartheta$) | 0.15046 |
| Coefficient of competition before generation 1381 ($\alpha_N$) | 0.10-0.35 |
| Migration rate of HGs ($m_{HG}$) | 0.15 |
| Migration rate of NFs ($m_{NF}$) | 0.05-0.5 |
| Growth rate of HGs ($r_{HG}$) | 0.2 |
| Growth rate of NFs ($r_{NF}$) | 0.55 |

* only used for scenarios AM1-AM5 (see below), † only used for scenario AM6

**Table S4. Pearson correlation coefficient for the three predictor variables used in the linear model describing levels of HG ancestry in NFs along the Continental route**. They were calculated with the *vif()* function from the “car” package in R.

| Variable 1 | Variable 2 | Pearson correlation coefficient | $p$-value |
| --- | --- | --- | --- |
| Latitude | Longitude | -0.32 | <0.00001 |
| Latitude | Generation | 0.34 | <0.00001 |
| Longitude | Generation | -0.26 | 0.0005 |

**Table S5. Linear models describing levels of hunter-gatherer (HG) ancestry in Neolithic farmers (NF) after applying different filtering criteria.** The models were specified in R using the lm() function as follows: $\log(\alpha_{f4}) \sim$ latitude + longitude + generation, where $\alpha_{f4}$ is the proportion of HG ancestry in the sample.

| | Dataset filtered for samples with $\lvert Z \rvert < 1$ | | Dataset filtered for genomes with at least 100k SNPs | |
| --- | --- | --- | --- | --- |
| Variable | Coefficient Estimate | *p*-value | Coefficient Estimate | *p*-value |
| Intercept | -16.92 | <0.0001 | -22.31 | <0.0001 |
| Latitude | 0.0377 | 0.0476 | 0.0915 | <0.0001 |
| Longitude | -0.0187 | 0.0077 | -0.0216 | 0.0131 |
| Generation | 0.00989 | <0.0001 | 0.01190 | <0.0001 |
